# Genin2: rapid genotyping tool for European avian influenza A(H5) viruses of clade 2.3.4.4b

**DOI:** 10.64898/2026.12.23.775754

**Authors:** Alessandro Sartori, Edoardo Giussani, Lara Cavicchio, Marta Dianati, Angela Salomoni, Bianca Zecchin, Gianpiero Zamperin, Isabella Monne, Alice Fusaro

## Abstract

In a One-health context, real-time genomic surveillance of the zoonotic highly pathogenic avian influenza H5 viruses of clade 2.3.4.4b is crucial for epidemic and pandemic preparedness. Characterizing reassortment events and the diffusion of emerging genotypes can be a time-consuming step that rarely scales effectively during large outbreaks. With Genin2, we freely distribute a Python software based on a Machine Learning approach that allows instantaneous classification with great precision of epidemiologically relevant clade 2.3.4.4b European genotypes characterized during the last consecutive epidemic waves (2020–2026).

## 1 Introduction

Highly pathogenic avian influenza A(H5) viruses pose a continuing threat at the wildlife–livestock–human interface, sustained by global circulation in wild birds and poultry and by increasing spillover into non-avian hosts (Adlhoch et al., 2022). Following the emergence of the `A/goose/Guangdong/1/1996` lineage, these viruses have diversified through sustained genetic evolution of the HA gene into multiple clades and recurrent reassortment events that have led to the emergence of a plethora of variants with different gene constellations (Bellido-Martín et al., 2026). The frequency of this phenomenon has dramatically increased since 2020, with the global diffusion of clade 2.3.4.4b A(H5) associated with an unprecedented expansion of its host range. Following the initial spread of this clade from the Eurasian continent to North America, the virus circulated independently on the two continents, leading to the generation of distinct genotypes through reassortment with LPAI viruses of Eurasian and American lineages, respectively (World Health Organization, 2025). Genotyping of new sequence data is typically carried out through a phylogenetic analysis of each of the eight gene segments, a process that is time-consuming and requires expert interpretation, making it unsuitable for integration into bioinformatics pipelines. This may represent an obstacle during emergency situations or large outbreaks when a rapid response is crucial. Although phylogenetic analysis of the eight gene segments remains the gold standard procedure to identify reassortment events, a simple bioinformatics tool that allows automatic identification of known genotypes from sequence data can be of great help during an epidemic or when thousands of genomic sequences need to be analyzed. Genin2 (GENotype INspector) is a cross-platform Python software that, thanks to a Machine-Learning (ML) approach, can rapidly assign phylogenetically identified genotypes, using the classification system described by Fusaro et al. (2024), to viruses of the H5 2.3.4.4b clade collected in Europe since 2020.

## 2 Working principles

Reassortment is one of the key mechanisms of avian influenza virus evolution and consists in the exchange of one or more gene segments between viruses. Each unique gene composition defines a genotype. For a given genome, the identification of the genotype of clade 2.3.4.4b H5Nx viruses, which have been circulating in Europe since 2020, is based on the classification and nomenclature system proposed by the European Reference Laboratory (EURL) for Avian Influenza, as described in Fusaro et al. (2024). This system is kept constantly updated by the EURL (https://github.com/izsvenezie-virology/genin2/blob/master/src/genin2/compositions.tsv).

This nomenclature has been widely adopted in several studies (Ahrens et al., 2024, 2026; Chrzastek et al., 2025; Domańska-Blicharz et al., 2023; Eid et al., 2025; Hagag et al., 2026; Meseko et al., 2026; Panova et al., 2025), as well as by European organizations (EFSA and ECDC) in their documents, such as the periodic quarterly monitoring reports (https://www.ecdc.europa.eu/en/avian-influenza-humans/surveillance-and-disease-data) or in Scientific Opinions (EFSA Panel on Animal Health and Animal Welfare (AHAW) et al., 2025). This nomenclature consists in the assignment of each viral sequence to a statistically supported phylogenetic cluster for each of the eight segments. The set of the eight cluster IDs defines a genotype.

This study describes the ML-based automation we implemented to infer the cluster IDs of European H5 2.3.4.4b genes and assign a genotype without the need to perform a phylogenetic analysis. Supplementary Table S1 lists all known genotypes, labeled following the aforementioned nomenclature system, and their gene constellations. This table is constantly updated and available at https://github.com/izsvenezie-virology/genin2/blob/master/src/genin2/compositions.tsv.

## 3 Dataset description

We assembled a dataset containing all clade 2.3.4.4b H5Nx genomes (partial and complete) collected in Europe since October 2020 and available in the GISAID EpiFlu platform (accessed on 09/06/2026). This clade is defined based on the phylogenetic clustering of the HA segment. Therefore, as the HA is common among all the viruses for which the genotype will be assigned using the described tool, all HA sequences were ignored for simplicity of analysis and development. Each downloaded sequence was then labeled with its segment name and corresponding Cluster ID according to the phylogenetic cluster it belongs to, as described in Fusaro et al. (2024). This dataset contains 22,458 sequences from 40 distinct major genotypes, and several minor genotypes identified on isolated occasions and represented by one or a few samples.

## 4 Implementation

In order for nucleotide sequences to be representable as fixed-dimensional vectors, they undergo a preprocessing step in which they are aligned to a predefined reference (EPI_ISL_14760713, using Biopython 1.85 `PairwiseAligner` with match_score= 1, mismatch_score= −1, open_gap_score= −4, extend_gap_score= −1) and are one-hot encoded as

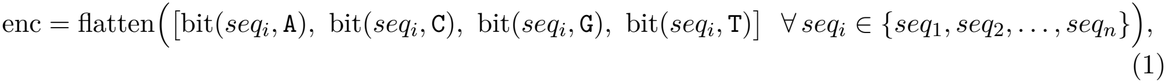

where *seq* is the input sequence, *seq*_*i*_ is the set of nucleotides defined by the IUPAC-degenerated base present at position *i* of *seq*, and bit(*deg, nt*) is defined as

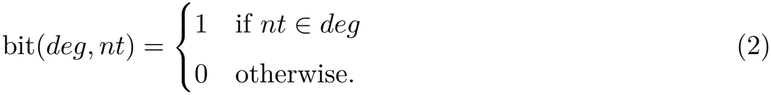

This results in a vector of length 4*n*, where *n* is the length of the alignment reference, and each nucleotide is represented by 4 bits, allowing full support for degenerations, including “N” = [1, 1, 1, 1] and “-” = [0, 0, 0, 0] (Figure 1).

**Figure 1:**
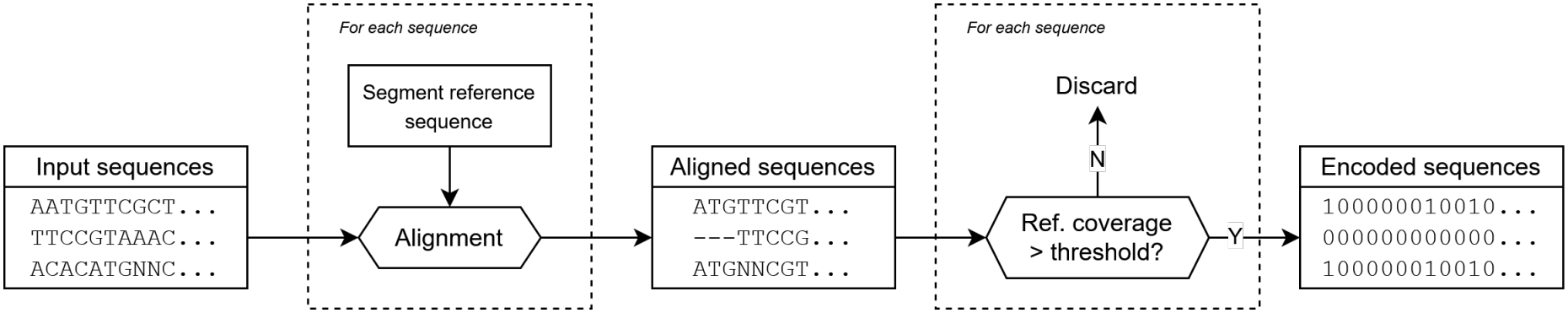
Preprocessing workflow of nucleotide sequences: inputs are aligned to a predefined reference and horizontal coverage is checked. Sequences are transformed into high-dimensional vectors by converting nucleotides to sets of four bits and unraveling the list.

Given that sequence quality is not always optimal, after the alignment a horizontal coverage check is performed by counting the number of valid bases (i.e., non-indels and non-degenerated) over the total length of the alignment reference. The minimum threshold for acceptance is computed after a preliminary model training (as described in Section 6) as follows: (i) *S* = 1,000 random sequences with coverage ≥ 99% are sampled from the dataset; (ii) for each sequence, *R* = 20 repetitions are performed; (iii) in each repetition, the sequence is progressively degraded by replacing a random 5% of valid nucleotides with “N”s; (iv) the trained model is used to predict the cluster IDs of the artificially degraded sequences; (v) at the end of the process, for each coverage value *c* and for each sequence *s*, a recall score is computed as

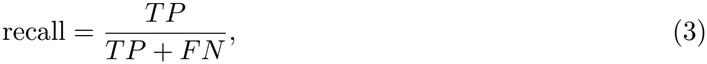

where *TP* and *FN* are the correct and incorrect predictions, respectively, for sequence *s* when its coverage was *c*; (vi) for each coverage value, the mean and standard deviation of its recall values are calculated and plotted; (vii) a minimum common coverage value is chosen such that all segments present a recall value above 0.9. As shown in Figure 2, the minimum coverage range is from 50% (for the NS gene) to 80% (for the MP gene). Thus, the highest coverage value of 80% was set as the threshold for all genes.

**Figure 2:**
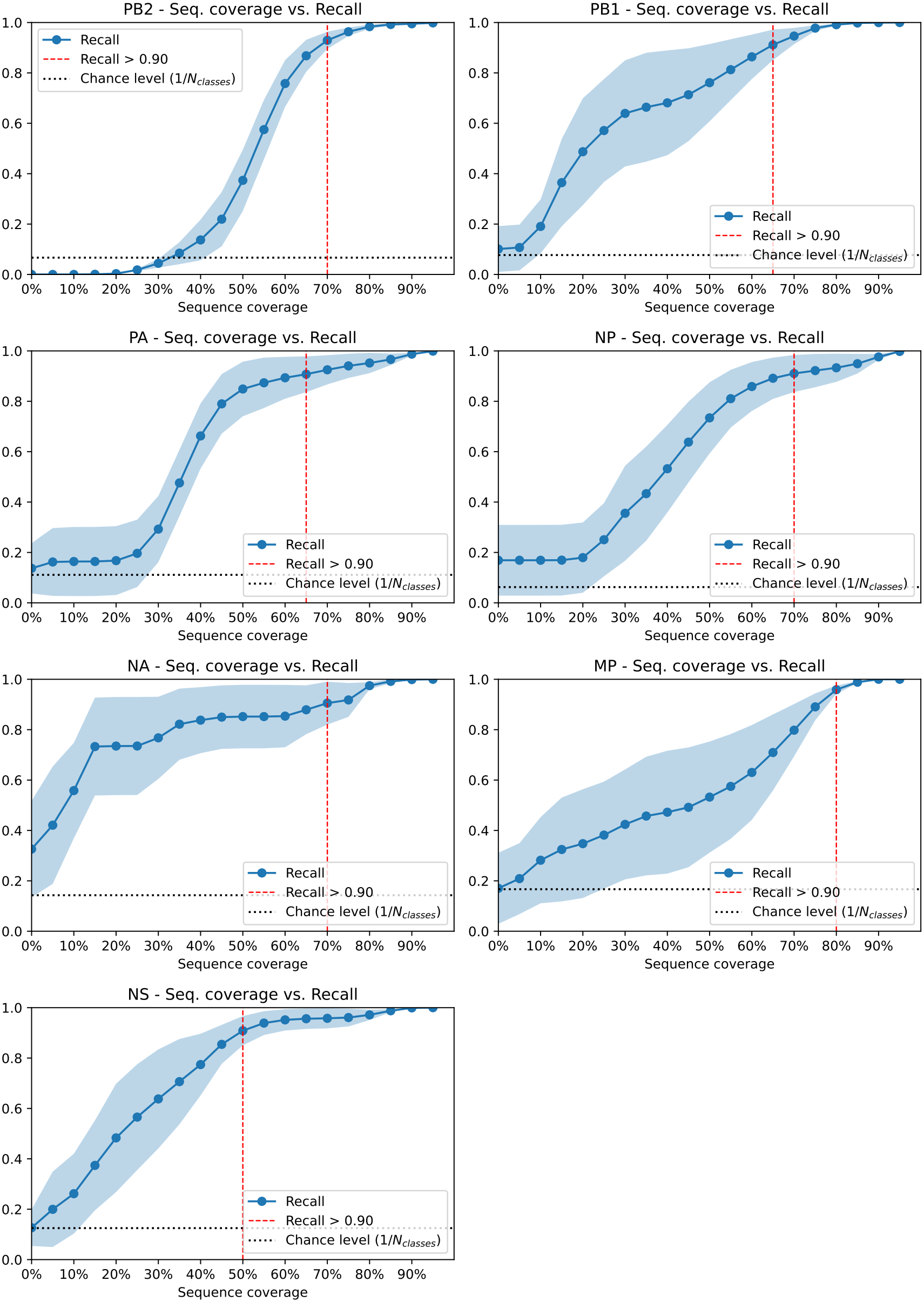
Model performances in terms of recall (mean and standard deviation), plotted against horizontal sequence coverage. For each panel, the vertical red dashed line indicates the sequence coverage value (x-axis) at which recall (y-axis) reaches 0.90.

## 5 Multi-class structure and outlier classes

After filtering and preprocessing, sequences are high-dimensional vectors that, when plotted after a t-Distributed Stochastic Neighbor Embedding (t-SNE) dimensionality reduction, form visible clusters compatible with phylogenetic groups (Figure 3).

**Figure 3:**
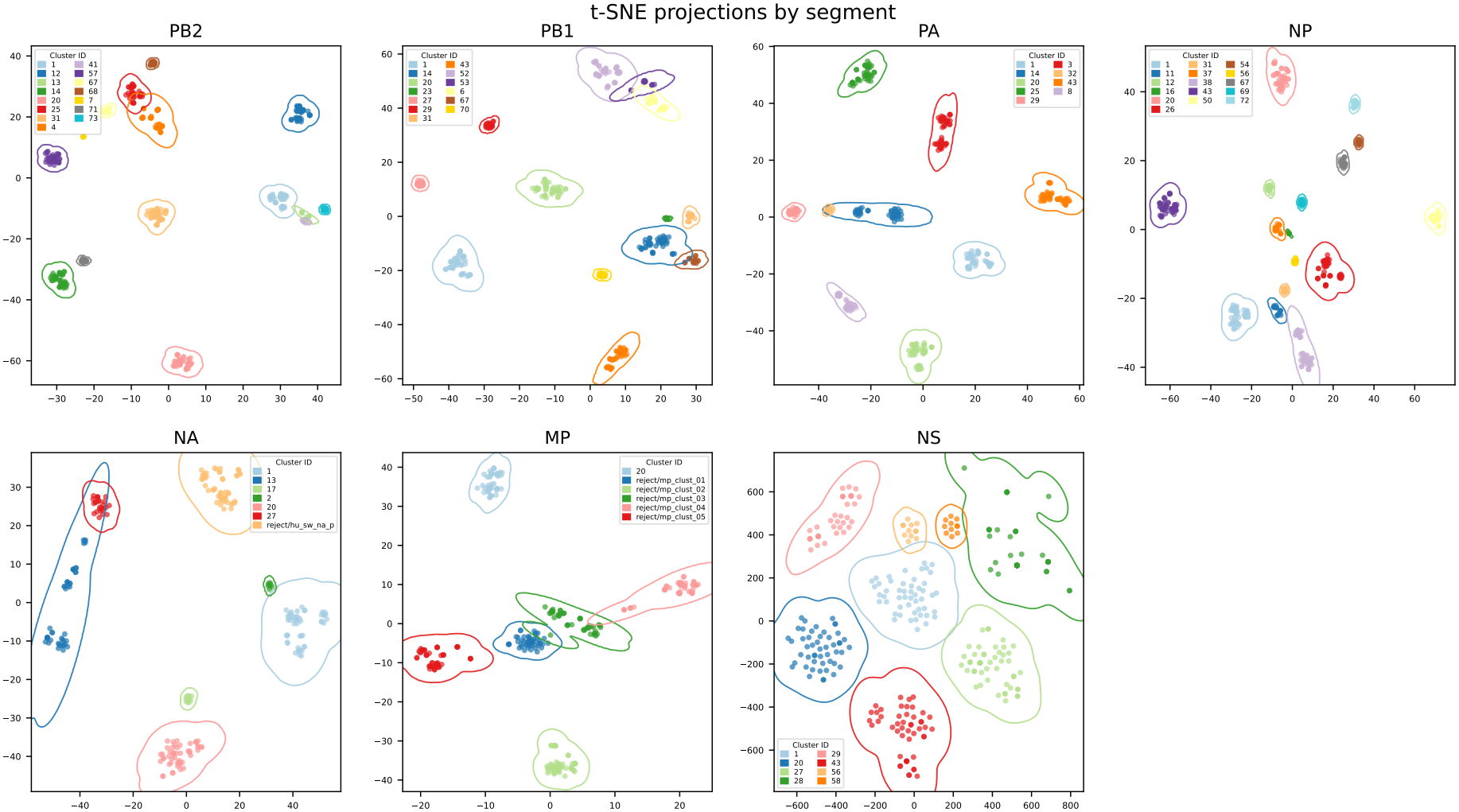
Plots of the first two components of a t-SNE dimensionality reduction for each gene segment. Each cluster ID is marked with a different color. Contours have been estimated to aid visualization using Gaussian Kernel-Density Estimation.

The M gene segment is highly conserved among all clade 2.3.4.4b H5Nx viruses and, besides a few exceptions, all sequences of the genotypes characterized in Europe since 2020 group into a single genetic cluster (Cluster ID=20) (data not shown). The first and simplest solution we tried was an unsupervised anomaly detector implemented with a one-class SVM, which however provided unsatisfactory performance. A considerable improvement was obtained when handling the MP segment with the same multi-class pipeline described for the other genes. This approach, however, requires at least two classes, which led to the decision to include a number of rejection classes.

To this aim, we downloaded from the GISAID EpiFlu platform (accessed 28/09/2026) all complete MP segments of avian influenza viruses collected between 2020 and the present from Europe and Asia (Eurasian lineage) (*N* = 19,352). Sequences were deduplicated using CD-HIT-EST (Li & Godzik, 2006) with a similarity threshold of 0.99 (*N* = 2,156, EPI_SET_261125ug). Phylogenetic clusters were inferred by using the Maximum Likelihood method implemented in IQ-TREE v2.3.6 (Minh et al., 2020). Branch support was assessed with the ultrafast bootstrap method with 1000 replicates (Hoang et al., 2018). Phylogenetic trees were visualized using FigTree v1.4.4 (https://tree.bio.ed.ac.uk/software/figtree) (Bandelt et al., 1999). ClusterPicker v1.2.5 (https://github.com/emmahodcroft/cluster-picker-and-cluster-matcher) was then used to extract a number of clusters to be used as rejection classes. Empirical tests yielded the best results with bootstrap ≥ 95 and genetic similarity ≤ 14%. All clade 2.3.4.4b sequences cluster as expected within a single group (Cluster ID=20). Of the 40 remaining clusters, those with at least 50 sequences were extracted (*N* = 5), labeled `mp_clust_01` through `mp_clust_05` (*N*_1_ = 94, *N*_2_ = 123, *N*_3_ = 102, *N*_4_ = 720, *N*_5_ = 79), and added as rejection classes (Figure 4).

**Figure 4:**
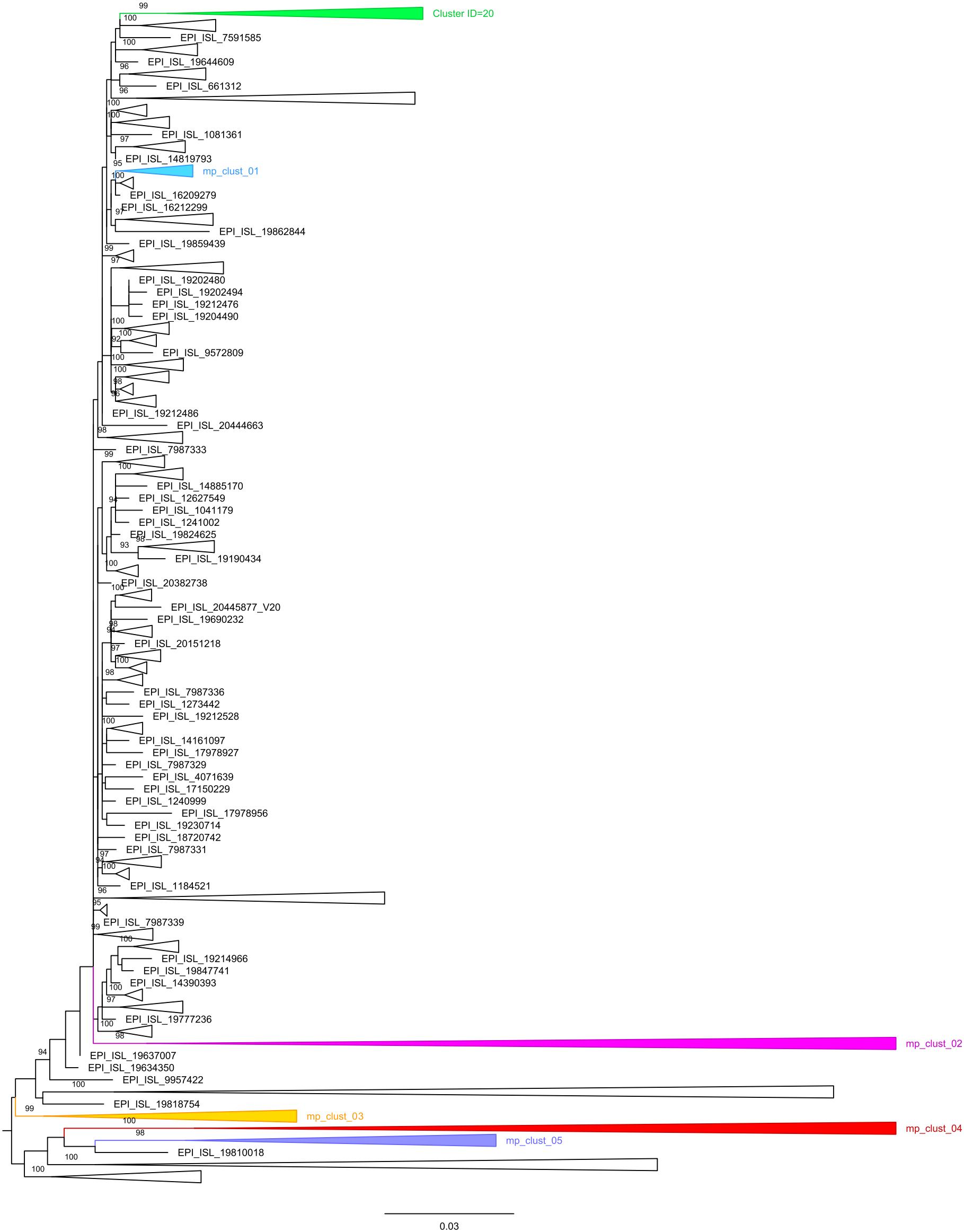
Maximum-likelihood phylogenetic tree of the Eurasian MP segment. In color, the six major clusters with *N*_sequences_ ≥ 50. Cluster IDs are indicated next to the colored clusters. The topmost group (green) is Cluster ID=20 and corresponds to 2.3.4.4b sequences. Numbers next to each node correspond to UF bootstrap values greater than 90.

## 6 Model selection

Considering the fully supervised multi-class setting and the limited size of the training set, a linear SVM was chosen because it is a well-established and competitive method for classification tasks with relatively small datasets. The seven genomic segments considered present varying degrees of complexity, length, and number of classes, which led to the decision to handle each segment independently of the others. Seven ML pipelines were therefore set up and independently trained and validated, each of which is organized as follows: (i) sequence data is aligned and one-hot encoded according to the process previously detailed; (ii) feature selection is obtained through dimensionality reduction, implemented as a feature low-variance cutoff; (iii) a linear SVM is fitted; (iv) a probability calibration regressor is fitted on the decision function, preventing data biases with a stratified 3-fold cross-validation; (v) a probability rejection threshold *t* is chosen to maximize the macro-averaged F1 score of the classes. This step is detailed in later sections when discussing outlier rejection.

Hyperparameter optimization on the pipeline is then carried out using a grid-search approach. Optimized hyperparameters are: (i) the variance cut-off threshold, calculated as *p*·(1−*p*), with *p* being the fraction of samples in which a given feature has the same value (chosen from {0.6, 0.7, 0.8, 0.9}); (ii) the “C” regularization parameter of the SVM, chosen from the set {10^−6^, … , 10^0^}. The grid-search optimizer is validated with a nested stratified 5-fold cross-validation. Table 1 lists the optimal hyperparameters for each segment.

**Table 1:**
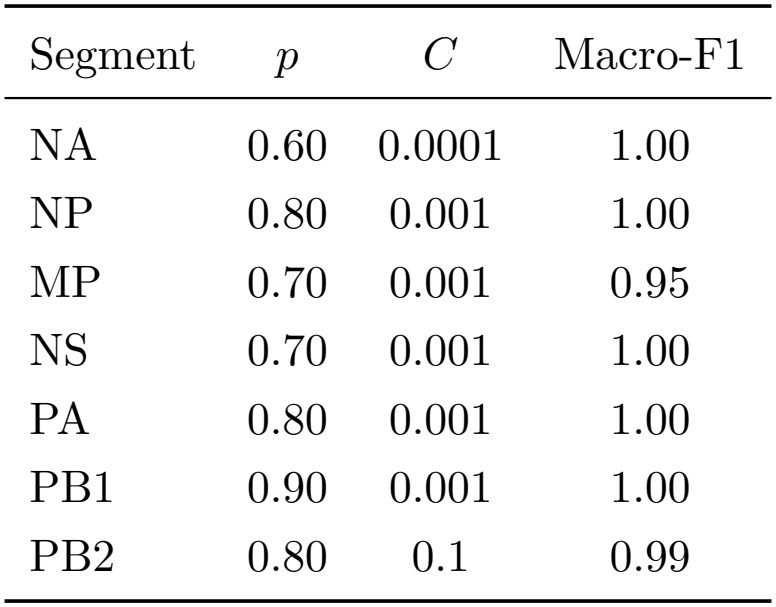
Optimal hyperparameters for each gene segment; *p* indicates the variance cutoff threshold and *C* indicates the SVM regularization parameter.

## 7 Class imbalance

The first step to mitigate class imbalance was to choose an upper limit on the number of sequences for each cluster. Following experimental trials, *N* = 50 proved to be sufficiently higher than the minimum needed to obtain consistent performance, and at the same time sufficiently low to be of the same magnitude as smaller classes.

Conversely, in order to choose a lower limit for the inclusion of a class in the training dataset, we computed a learning curve for each segment and evaluated at which cardinality classes provide a consistent enough performance. We first established a minimum number of sequences needed for proper validation, equal to 2 · *K*, where *K* is the number of cross-validation folds (i.e., at least 2 sequences for each fold), which represents a lower bound for the set of dataset sizes to be tested, *N*_*t*_ = {*n*_*v*_, … , 10}. Figure 5 displays all learning curves, built as follows: (i) classes with fewer than max(*N*_*t*_) sequences are discarded; (ii) for each *n*_*t*_ ∈ *N*_*t*_, *r* = 300 repetitions are performed in which a classifier is trained and scored; (iii) for each of the *r* repetitions, the *K* macro-averaged F1 measures of the *K* folds are averaged and plotted; (iv) population mean and standard deviation are computed; (v) the lower limit for including a class in the model is the minimum *n*_*t*_ for which the mean score is greater than 0.99 and the standard deviation is less than 0.01 (indicated in the plots as “saturation point”).

**Figure 5:**
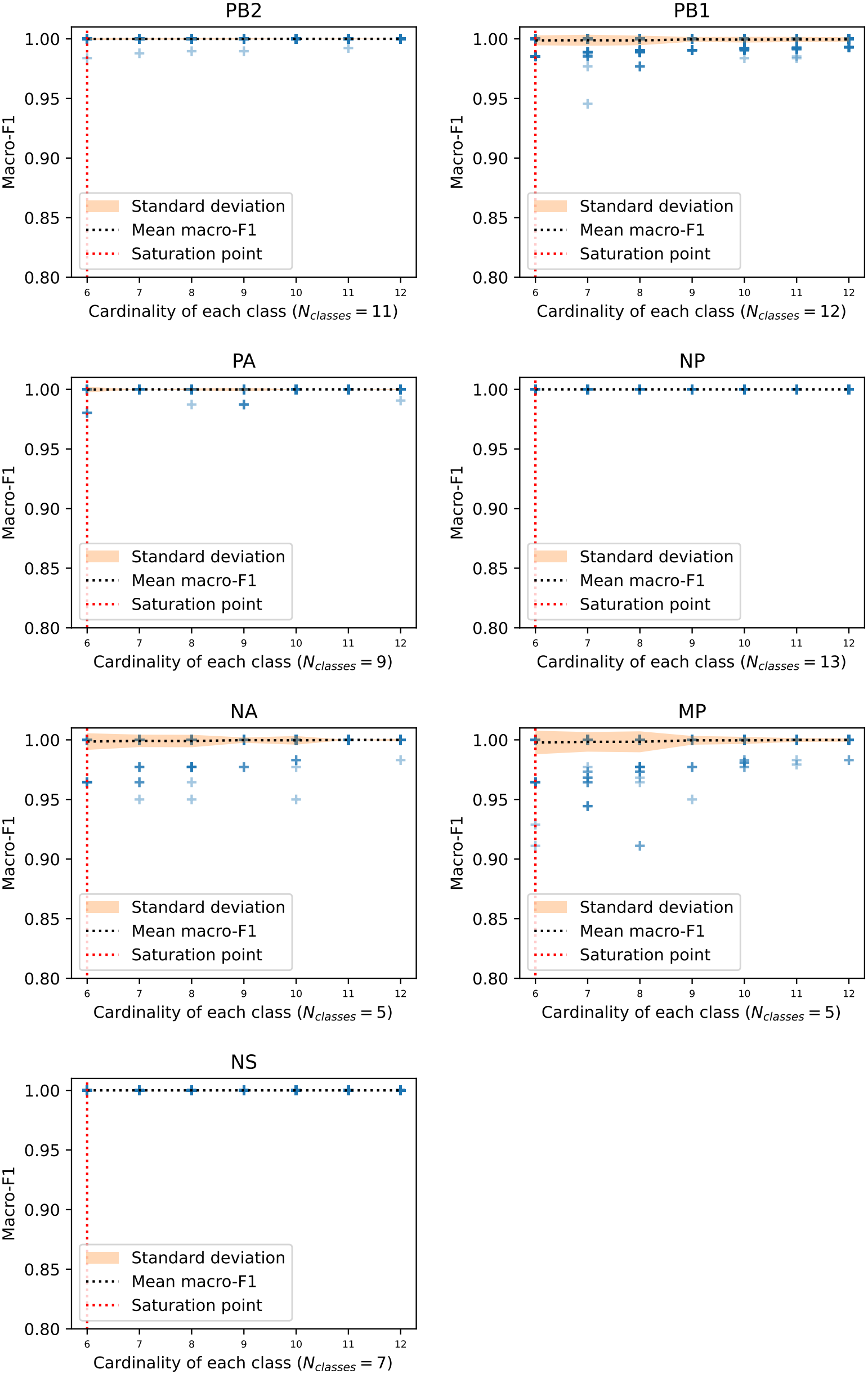
Learning curves of the seven segments show macro-F1 scores (blue markers, at 0.4 opacity to highlight dense overlaps) for each repetition at each class cardinality. The red dotted vertical line indicates the minimum cardinality at which mean *>* 0.99 and standard deviation *<* 0.01 (saturation point).

As an expected consequence of the margin maximization principle at the core of SVMs, even a small set of data points appears to be enough to define optimal decision boundaries, showing learning-curve saturation at *n*_*t*_ = 6 for all segments (chosen as the lower bound for *n*_*t*_ as a consequence of the *k*-fold cross-validation with *K* = 3). This threshold filters out 22 clusters of minor genotypes. After applying the two criteria described in this section (*N*_min_ = 6, *N*_max_ = 50), the dataset distribution appears as depicted in Figure 6.

**Figure 6:**
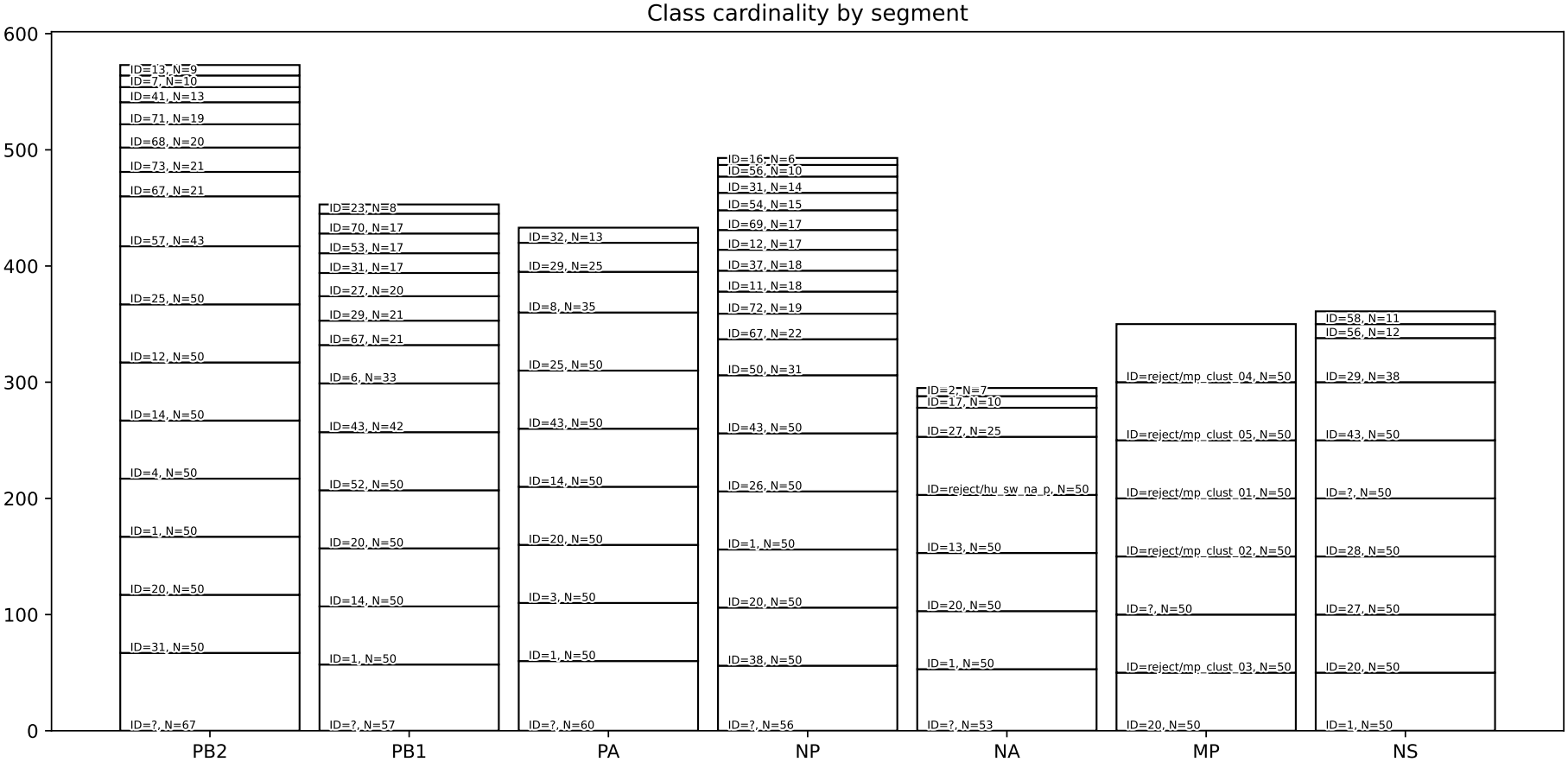
Composition of the dataset. Excessive class imbalance is mitigated by setting lower and upper bounds to class cardinality (6 and 50, respectively).

## 8 Performance evaluation

We compared the execution requirements of Genin2 on different platforms and concluded that the resource footprint is roughly constant across hardware configurations, operating systems, and size of input dataset, showing only minor variations in throughput proportional to processor frequency. To assess the performance of Genin2 in terms of prediction efficacy, two aspects are taken into account: correctness in the cluster assignment of sequences of clade 2.3.4.4b, and flagging of outliers (i.e., genotypes emerging from novel reassortment events). The former aspect is evaluated during hyperparameter optimization, when cross-validation occurs and the F1-score is maximized, as summarized in Table 1. The latter aspect is optimized and evaluated at step (v) of Model Selection, after hyperparameter optimization, when the probability regressor is calibrated and a threshold *t* is chosen to maximize the outlier rejection fitness. This fitness is calculated as the macro-averaged F1-score over all classes of the validation dataset (as sampled in the specific fold), joined with a class of outliers labeled “?” and sampled from a dedicated dataset built from all clusters that were discarded by the low-cardinality threshold. The parameter *t* is chosen by iterating from 0.20 to 1.00 with a step of 0.05. Optimal values are PB2: 0.85, PB1: 0.50, PA: 0.55, NP: 0.50, NA: 0.35, MP: 0.55, NS: 0.50.

A second, more thorough test was carried out after building a large dataset to verify proper outlier rejection, as well as to evaluate the recognition of the European genotypes in other geographical regions. Specifically, these were EA-2020-A, EA-2020-C, EA-2021-AB, EA-2024-DI, EA-2024-DV and EA-2020-I in Asia, and EA-2020-C (corresponding to the GenoFlu genotypes A1, A2, A3 and A5) and EA-2020-I (corresponding to the GenoFlu genotype A6) in the Americas. Specifically, all clade 2.3.4.4b sequences from America and Asia available in GISAID from October 2020 were downloaded, for a total of 3,676 Asian sequences (EPI_SET_261125mw) and 25,513 American sequences (EPI_SET_261125cg). Genotype assignments were obtained using GenoFlu (https://github.com/USDA-VS/GenoFLU) for the American sequences, while Asian sequences were assessed through phylogenetic analysis of the gene segments, including the corresponding reference sequences. Genin2 was able to correctly identify 100% of the European genotypes and to correctly reject as “unknown” all the non-European genotypes.

Moreover, we assessed Genin2’s ability to reject sequences originating from subtypes endemically circulating in non-avian hosts, such as swine or human influenza viruses. Since reassortment of clade 2.3.4.4b with swine or human influenza A viruses could potentially generate viruses with increased zoonotic or pandemic potential, it is important to ensure that the gene segments of these viruses are correctly identified as outliers. To this aim, we downloaded from GISAID (accessed 01/10/2026) and tested 300,200 swine and human H1N1, H1N2, and H3N2 influenza A sequences (EPI_SET_261125pv). Genin2 correctly classified all internal gene and N2 sequences as “unknown”, but incorrectly assigned some of the N1 sequences to an existing N1 class (ID=1). Although swine- and human-origin N1 sequences differ from the avian N1 sequences targeted by the tool, this behavior might be explained by these sequences being sufficiently close to the latter in the feature space to fall within the N1 decision region of the linear SVM. The correct rejection of N2 sequences indicates that this issue is specific to the separation of target and non-target N1 sequences, rather than reflecting a general inability to reject sequences from non-avian hosts.

To address this limitation, we introduced a dedicated rejection class containing those swine- and human-origin N1 sequences that were being misclassified (corresponding to the pdm lineage). By explicitly labeling these sequences during training, the linear SVM can learn to distinguish non-target N1 sequences from the avian N1 sequences of interest, reducing their incorrect assignment to the N1 class. Specifically, 12,486 swine- and human-origin N1 sequences were assembled into the rejection class `hu_sw_na_p` and used to retrain the model (EPI_SET_261112nk). To summarize model performance on both inlying and outlying sequences, confusion matrices were constructed from the predictions on 50 random sequences sampled from each class of the initial dataset, the “?” class, and the rejection classes (prefixed with “reject/” in the plots) (Figure 7).

**Figure 7:**
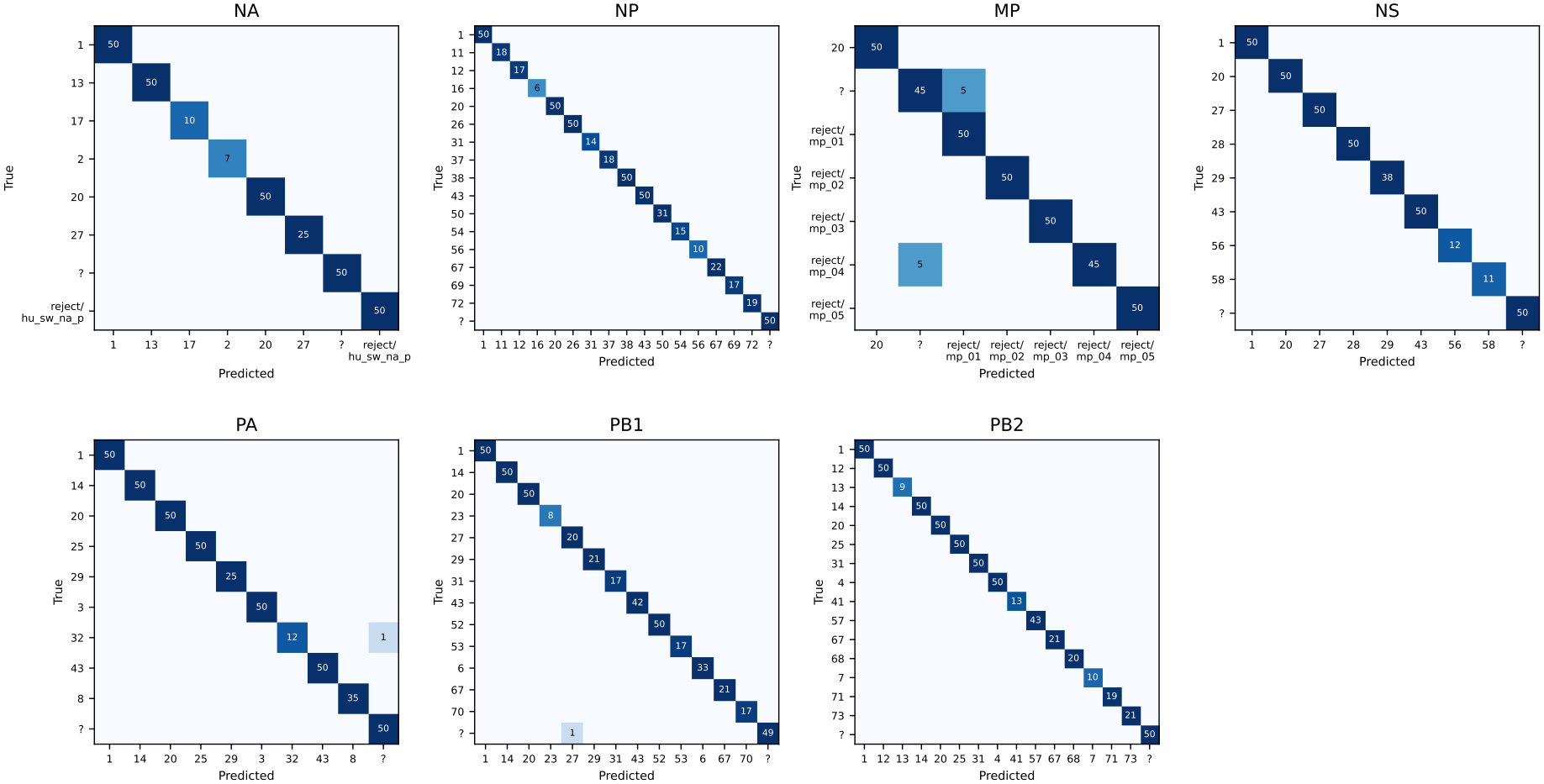
Confusion matrices for the seven segments. True and predicted Cluster IDs are shown on the y- and x-axis, respectively. At each cell, the number indicates the number of sequences belonging to the label of that row and classified as the label of that column.

## 9 Software availability

Genin2 is freely distributed as an open-source command-line utility that can be run on any modern machine, reaching throughput values well over 1,000 sequences per minute on a standard office laptop. It is integrated in the Python package ecosystem through PyPI, allowing single-command installation and upgrades on any computer, and it is also available in Bioconda, on GitHub, and as a Nextflow module in nf-core. Moreover, the software has been integrated into the GISAID EpiFlu platform (https://gisaid.org), where genotype assignments are automatically provided for each submitted strain of clade 2.3.4.4b and can be used to filter and explore sequences by genotype.

## 10 Discussion and conclusions

The rapid and continuous evolution of clade 2.3.4.4b A(H5) viruses poses substantial challenges to genomic surveillance, particularly in regions such as Europe, where a high number of reassortant genotypes co-circulate and are frequently replaced. In this study, we address a critical gap by providing an automated, region-specific tool for the genotyping of European A(H5) viruses, enabling standardized and near real-time characterization of circulating gene constellations. By reducing the reliance on manual phylogenetic interpretation, this approach improves scalability and timeliness during epidemic waves, when rapid data interpretation is essential to support surveillance and risk assessment. Moreover, this tool facilitates the identification of newly emerging reassortants that may warrant further biological or epidemiological investigation.

In recent years, Europe has become not only an important hotspot for the emergence of new genotypes but also a hub for other continents. Multiple virus spreads from Europe to the Americas, Asia, and Africa have recently been described (Brown & Neil, 2026). Thanks to its rapid data-processing capabilities, Genin2 can be extremely useful for analyzing global sequences and identifying the global spread of European genotypes. For the American continent, an alternative nomenclature has been developed (Chrzastek et al., 2025), and the characterization of these genotypes can be performed using GenoFlu software. Thanks to the integration of both Genin2 and GenoFlu into the GISAID EpiFlu database, the European and American nomenclatures can be easily compared and the few common genotypes identified. Moreover, a global genotyping classification (https://github.com/id-bioinfo/ggFlu) has recently been developed within the OFFLU global network of experts (https://offlu.org) and is harmonized with the classification system recognized by Genin2. However, the availability of a regional classification and nomenclature, which can be rapidly and constantly updated by the European Reference Laboratory for Avian Influenza, as well as an up-to-date software capable of performing real-time, large-scale characterization, is essential for monitoring the evolution and spread of this HPAI H5 clade with zoonotic potential and for rapidly informing stakeholders of newly emerging variants that may represent a threat to animal or public health.

## Funding

This work was supported by the NextGenerationEU–MUR PNRR Extended Partnership initiative on Emerging Infectious Diseases (Project no. PE00000007, INF-ACT). Views and opinions expressed are, however, those of the author(s) only and do not necessarily reflect those of the European Union or REA. Neither the European Union nor the granting authority can be held responsible for them. This work was funded by the European Union under grant agreement no. 101084171 (Kappa-Flu).

Views and opinions expressed are, however, those of the author(s) only and do not necessarily reflect those of the European Union or REA. Neither the European Union nor the granting authority can be held responsible for them.

## Data availability

Sequences used to build the datasets are obtainable from GISAID with reference EPI_SET_261125xs. The Python codebase is freely available for consultation and download at https://github.com/izsvenezie-virology/genin2. Documentation and FAQs are available at https://izsvenezie-virology.github.io/genin2. Pre-built packages are installable from https://pypi.org/project/genin2. The latest software version at the time of writing is v2.1.8, and a permanent archive is preserved at https://doi.org/10.5281/zenodo.25376890.

## References

Adlhoch, C., Baldinelli, F., Fusaro, A., & Terregino, C. (2022). Avian influenza, a new threat to public health in Europe? Clinical Microbiology and Infection, 28(2), 149–151. 10.1016/j.cmi.2021.11.005

Ahrens, A. K., Grund, C., Beer, M., Harder, T. C., & Pohlmann, A. (2026). Germany as a key transit hub for the emergence and spread of high pathogenicity avian influenza H5 clade 2.3.4.4b reassortants in Europe. Frontiers in Microbiology, 17, 1824729. 10.3389/fmicb.2026.1824729

Ahrens, A. K., Pohlmann, A., Grund, C., Harder, T., & Beer, M. (2024). Novel genotypes of highly pathogenic avian influenza H5N1 clade 2.3.4.4b viruses, Germany, November 2023. Emerging Infectious Diseases, 30(8). 10.3201/eid3008.240103

Bandelt, H. J., Forster, P., & Rohl, A. (1999). Median-joining networks for inferring intraspecific phylogenies. Molecular Biology and Evolution, 16(1), 37–48. 10.1093/oxfordjournals.molbev.a026036

Bellido-Martín, B., Rijnink, W. F., Iervolino, M., Kuiken, T., Richard, M., & Fouchier, R. A. M. (2026). Evolution, spread and impact of highly pathogenic H5 avian influenza A viruses. Nature Reviews Microbiology, 24(1), 45–60. 10.1038/s41579-025-01189-4

Brown, I. H., & Neil, C. (2026). Epidemiology and impact of high pathogenicity avian influenza in Europe 2020–2025. Canadian Journal of Microbiology, 72, 1–11. 10.1139/cjm-2025-0214

Chrzastek, K., Lieber, C. M., & Plemper, R. K. (2025). H5N1 clade 2.3.4.4b: Evolution, global spread, and host range expansion. Pathogens, 14(9), 929. 10.3390/pathogens14090929

Domańska-Blicharz, K., Świętoń, E., Świątalska, A., Monne, I., Fusaro, A., Tarasiuk, K., Wyrostek, K., Styś-Fijoł, N., Giza, A., Pietruk, M., Zecchin, B., Pastori, A., Adaszek, Ł., Pomorska-Mól, M., Tomczyk, G., Terregino, C., & Winiarczyk, S. (2023). Outbreak of highly pathogenic avian influenza A(H5N1) clade 2.3.4.4b virus in cats, Poland, June to July 2023. Eurosurveillance, 28(31). 10.2807/1560-7917.ES.2023.28.31.2300366

EFSA Panel on Animal Health and Animal Welfare (AHAW), ECDC, Alvarez, J., Boklund, A., Dippel, S., Dórea, F., Figuerola, J., Herskin, M. S., Michel, V., Miranda Chueca, M. Á., Nannoni, E., Nielsen, S. S., Nonno, R., Riber, A. B., Stegeman, J. A., Ståhl, K., Thulke, H., Tuyttens, F., Winckler, C., et al. (2025). Preparedness, prevention and control related to zoonotic avian influenza. EFSA Journal, 23(1). 10.2903/j.efsa.2025.9191

Eid, S., Hagag, N. M., Mosaad, Z., Bakry, N. R., Elhusseiny, M. H., Mady, W. H., Erfan, A., Amer, F., Mahana, O., Yehia, N., Elsayed, M. M., Said, D., Abdelbaset, A., Yonis, A. E., Reda, R. M., Saif, M. A., Abdelmawgoud, A. I., El-Aried, T. A., Said, M., et al. (2025). Genomic surveillance and evolution of co-circulating avian influenza H5N1 and H5N8 viruses in Egypt, 2022–2024. Emerging Microbes & Infections, 14(1), 2562046. 10.1080/22221751.2025.2562046

Fusaro, A., Zecchin, B., Giussani, E., Palumbo, E., Agüero-García, M., Bachofen, C., Bálint, Á., Banihashem, F., Banyard, A. C., Beerens, N., Bourg, M., Briand, F.-X., Bröjer, C., Brown, I. H., Brugger, B., Byrne, A. M. P., Cana, A., Christodoulou, V., Dirbakova, Z., et al. (2024). High pathogenic avian influenza A(H5) viruses of clade 2.3.4.4b in Europe—Why trends of virus evolution are more difficult to predict. Virus Evolution, 10(1), veae027. 10.1093/ve/veae027

Hagag, N. M., Adel, A., Zaher, M. R., Zanaty, A., Said, D., Shaaban, A., Saleh, M. M., Nabil, N. M., Tawakol, M. M., Hassan, H. M., Hussien, W. I., Radwan, N., Tennakoon, C., Al-Aqnas, H., Eid, S., Mosaad, Z., & Samy, A. (2026). First detection of high pathogenicity avian influenza A(H5N1) clade 2.3.4.4b genotype EA-2024-DI.2.1 in Egypt associated with migratory wild birds. Molecular Biology. 10.64898/2026.09.12.750890

Hoang, D. T., Chernomor, O., Von Haeseler, A., Minh, B. Q., & Vinh, L. S. (2018). UFBoot2: Improving the ultrafast bootstrap approximation. Molecular Biology and Evolution, 35(2), 518–522. 10.1093/molbev/msx281

Li, W., & Godzik, A. (2006). Cd-hit: A fast program for clustering and comparing large sets of protein or nucleotide sequences. Bioinformatics, 22(13), 1658–1659. 10.1093/bioinformatics/btl158

Meseko, C., Zecchin, B., Go-Maro, E. W., Dianati, M., Mkpuma, N., Inuwa, B., Bakam, J., Olawuyi, K., Gado, D., Giussani, E., Fusaro, A., Bortolami, A., Palumbo, E., Terregino, C., & Monne, I. (2026). Emergence and rapid spread of a new reassortant high pathogenicity H5N1 clade 2.3.4.4b avian influenza virus in Nigeria. Influenza and Other Respiratory Viruses, 20(5), e70260. 10.1111/irv.70260

Minh, B. Q., Schmidt, H. A., Chernomor, O., Schrempf, D., Woodhams, M. D., Von Haeseler, A., & Lanfear, R. (2020). IQ-TREE 2: New models and efficient methods for phylogenetic inference in the genomic era. Molecular Biology and Evolution, 37(5), 1530–1534. 10.1093/molbev/msaa015

Panova, A. S., Kolosova, N. P., Svyatchenko, S. V., Goncharova, N. I., Danilenko, A. V., Boldyrev, N. D., Shadrinova, K. N., Vasiltsova, N. N., Egorova, M. L., Onkhonova, G. S., Gudymo, A. S., Bragina, M. K., Ryzhikov, A. B., & Marchenko, V. Yu. (2025). Genetic diversity of A(H5N1) avian influenza viruses isolated from birds and seals in Russia in 2023. Scientific Reports, 15(1), 16773. 10.1038/s41598-025-00417-4

World Health Organization. (2025). Genetic and antigenic characteristics of zoonotic influenza A viruses and development of candidate vaccine viruses for pandemic preparedness. https://cdn.who.int/media/docs/default-source/influenza/who-influenza-recommendations/vcm-sh-2025/c.-26-september-2025-antigenic-and-genetic-characteristics-of-zoonotic-influenza-a-viruses-and-development-of-candidate-vaccine-viruses-for-pandemic-preparedness.pdf

