## Supplementary Table 1 for "Genin2: rapid genotyping tool for European avian influenza A(H5) viruses of clade 2.3.4.4b"

Supplementary Table S1: List of all genotypes and their compositions

| **Genotype** | **PB2** | **PB1** | **PA** | **HA** | **NP** | **NA** | **MP** | **NS** |
| --- | --- | --- | --- | --- | --- | --- | --- | --- |
| EA-2020-A | 20 | 20 | 20 | 20 | 20 | 20 | 20 | 20 |
| EA-2021-AB | 31 | 1 | 3 | 20 | 38 | 1 | 20 | 1 |
| EA-2021-AD | 4 | 27 | 1 | 20 | 31 | 1 | 20 | 1 |
| EA-2021-AF | 12 | 6 | 1 | 20 | 50 | 1 | 20 | 29 |
| EA-2021-AH | 12 | 1 | 1 | 20 | 1 | 1 | 20 | 1 |
| EA-2021-AI | 7 | 1 | 8 | 20 | 37 | 1 | 20 | 29 |
| EA-2021-AL | 1 | 1 | 1 | 20 | 11 | 1 | 20 | 1 |
| EA-2022-AM | 1 | 1 | 1 | 20 | 12 | 1 | 20 | 1 |
| EA-2022-AU | 19 | 1 | 14 | 20 | 21 | 22 | 20 | 1 |
| EA-2021-BA | 13 | 1 | 1 | 20 | 1 | 1 | 20 | 1 |
| EA-2022-BB | 31 | 1 | 43 | 20 | 43 | 1 | 20 | 43 |
| EA-2020-C | 1 | 1 | 1 | 20 | 1 | 1 | 20 | 1 |
| EA-2022-CC | 12 | 1 | 8 | 20 | 38 | 1 | 20 | 1 |
| EA-2022-CH | 31 | 1 | 3 | 20 | 26 | 1 | 20 | 1 |
| EA-2023-CK | 4 | 1 | 3 | 20 | 38 | 1 | 20 | 1 |
| EA-2020-D | 20 | 20 | 20 | 20 | 20 | 27 | 20 | 20 |
| EA-2020-E | 20 | 20 | 29 | 20 | 20 | 27 | 20 | 20 |
| EA-2020-G | 31 | 31 | 32 | 20 | 12 | 17 | 20 | 1 |
| EA-2021-I | 25 | 14 | 25 | 20 | 26 | 13 | 20 | 28 |
| EA-2021-J | 31 | 23 | 5 | 20 | 26 | 2 | 20 | 28 |
| EA-2021-L | 25 | 1 | 1 | 20 | 1 | 13 | 20 | 1 |
| EA-2021-O | 20 | 29 | 14 | 20 | 20 | 20 | 20 | 20 |
| EA-2021-P | 31 | 23 | 3 | 20 | 26 | 2 | 20 | 28 |
| EA-2021-Q | 20 | 20 | 20 | 20 | 26 | 20 | 20 | 20 |
| EA-2023-DA | 4 | 52 | 3 | 20 | 38 | 1 | 20 | 27 |
| EA-2023-DB | 31 | 53 | 3 | 20 | 38 | 1 | 20 | 1 |
| EA-2023-DG | 57 | 1 | 14 | 20 | 38 | 1 | 20 | 1 |
| EA-2024-DI | 14 | 14 | 3 | 20 | 38 | 1 | 20 | 27 |
| EA-2023-DJ | 31 | 52 | 3 | 20 | 26 | 1 | 20 | 58 |
| EA-2024-DR | 57 | 53 | 3 | 20 | 16 | 1 | 20 | 27 |
| EA-2023-DT | 31 | 43 | 43 | 20 | 43 | 1 | 20 | 43 |
| EA-2024-DV | 67 | 67 | 3 | 20 | 67 | 1 | 20 | 27 |
| EA-2024-EA | 4 | 14 | 3 | 20 | 38 | 1 | 20 | 27 |
| EA-2024-EE | 14 | 14 | 3 | 20 | 26 | 1 | 20 | 27 |
| EA-2024-EF | 14 | 14 | 3 | 20 | 54 | 1 | 20 | 27 |
| EA-2026-FA | 31 | 14 | 3 | 20 | 26 | 1 | 20 | 27 |
| EA-2026-FB | 68 | 70 | 3 | 20 | 69 | 1 | 20 | 27 |
| EA-2026-FC | 68 | 14 | 3 | 20 | 38 | 1 | 20 | 27 |
| EA-2025-FD | 73 | 14 | 3 | 20 | 38 | 1 | 20 | 27 |
| EA-2026-FE | 71 | 14 | 3 | 20 | 72 | 1 | 20 | 27 |
